# Building an integrative data management plan for collaborative, long-term ecological research

**DOI:** 10.64898/2026.12.01.770667

**Authors:** Alexander R. B. Goetz, Martin Funches, Jonathan Kim, Ethan Dao, Emma Wu, Jessica Yao, Jessica W. Wright, Victoria L. Sork

## Abstract

Long-term ecological and evolutionary studies generate complex datasets that are difficult to curate, integrate, and maintain over time, particularly in research environments with limited computational or financial resources. At the same time, funding agencies and journals increasingly emphasize data accessibility, reproducibility, and long-term archiving. Despite these demands, many research groups lack practical frameworks for developing sustainable data management systems that support both collaborative research and public data access. Here, we describe the development of a flexible, low-cost data management system for a long-term study of a California endemic oak species. The system integrates twelve years of phenotypic and genetic data collected from 3,674 trees across two common garden sites. Datasets were linked through shared identifiers and organized within a relational database architecture, then made accessible through an interactive web portal that supports intuitive querying, visualization, and secure data access for both researchers and public users. By combining open-source software with existing institutional computing infrastructure, we developed a scalable and maintainable platform that can be implemented and managed by academic research groups without extensive computational expertise. All supporting code has been publicly released to encourage reuse in other long-term ecological and evolutionary studies. This case study demonstrates how modern open-source tools can facilitate reproducible data management, improve collaboration across interdisciplinary teams, and support the long-term preservation and accessibility of biological research data.

**Open research statement:** All code used to clean and organize data is available freely at https://github.com/arbgoetz/QPLAD_data_management_public/ with identifying information related to the database removed. Source code for our interactive web portal is available freely at https://github.com/jkim1626/sork. This paper does not rely on data for inference, but the system we describe contains a combination of published and unpublished data. Published datasets are accessible via our interactive web portal (https://sorklab2.eeb.ucla.edu/app/) and are archived in FigShare (https://doi.org/10.6084/m9.figshare.9999629, https://doi.org/10.6084/m9.figshare.14524338, https://doi.org/10.6084/m9.figshare.14241884). Future data will be made public as associated research is published.

## Introduction

Collaborative ecological research depends on effective data management systems. Long-term research collaborations produce large volumes of interconnected data that support powerful inferences about ecosystem change over time (Lindenmayer et al. 2012, Jackson 2023). In recognition of the need to manage and preserve data systematically, major funding institutions like the United States National Science Foundation and European Research Council now require submission of a formal data management plan as part of the application process (https://www.nsf.gov/funding/data-management-plan; https://erc.europa.eu/manage-your-project/open-science). In addition, many peer-reviewed journals now require that data, metadata, and code underlying publications are archived in open repositories (Sholler et al. 2019, Berberi and Roche 2021). Data management starts long before publication, and effective internal data management systems make it easier to share data with other researchers and the public (Aubin et al. 2020).

Formal management of long-term, interdisciplinary ecological data presents logistical and technical challenges. Complex datasets may include information collected at a variety of spatial and temporal scales, and long-term studies involve repeated sampling of the same individuals or study sites (e.g., Fancy and Bennetts 2012, Kolb et al. 2013, Kaplan et al. 2021). Ecological research projects often begin with an *ad-hoc*, informal approach to data management before a formal system can be established, potentially resulting in a high volume of unlinked data. Moreover, ecological research often requires flexible data management systems. Study protocols often change unexpectedly because biological systems are unpredictable (Kuebbing et al. 2018). Also, collaborative studies often foster smaller projects by collaborators and students (Lindenmayer et al. 2012), which may result in new types of data at different spatial or temporal scales than the core datasets. Finally, hurdles like turnover of personnel and data loss from technological obsolescence can hinder long-term data storage, sharing, and archiving (Michener et al. 1987, Lamb 2017). Therefore, it can be difficult to combine large volumes of data into a format that allows researchers to share their data with others in the long term and properly archive it.

Best practices based on large-scale public data repositories can provide useful inspiration for solving local data management challenges (Box 1), but additional planning is required to tailor a system to the specific needs of the collaborators. A major goal of public repositories like the TRY plant traits database (Kattge et al. 2011, 2020) and the Environmental Data Initiative (edirepository.org) is to allow researchers to harmonize data from disparate sources (Rüegg et al. 2014, Wilkinson et al. 2016), which is also necessary when combining data collected by different people as part of a collaborative project. However, these repositories are primarily intended for stable archiving and therefore insufficient to manage actively growing longitudinal datasets during projects’ lifetimes (Porter 2018). Fortunately, the smaller scale of individual collaborations also means that data management requires fewer personnel and financial resources to maintain and can be customized to collaborators’ specifications (Kolb et al. 2013, Hunt et al. 2015), while adhering to broader recommendations for effective data storage.

Because researchers interact directly with raw data and apply a wide range of downstream analyses, overly abstract or technically complex storage systems can hinder productivity. Commonly cited best practices in large-scale data management are intended to maximize storage efficiency and compatibility with other datasets instead of easy access to raw data by users, largely because many of these systems were originally developed for business applications (Porter 2018). Because scientific researchers interact directly with raw data and use it in a wide range of downstream transformations and analyses, additional effort and abstraction of data storage systems can hinder productivity. An intuitive but full-featured graphical user interface can therefore be used so that users do not have to directly query a database. This strategy is extremely common in commercial contexts and public data repositories (e.g., the National Ecological Observatory Network: neonscience.org) and modern tools make it very feasible to build small, lightweight web applications to facilitate internal data access. A custom-built user interface can be closely tailored to project workflows and promote efficient data management.

To provide a concrete example of how to implement a formal data management plan in ecology with associated genetic, environmental, and phenotypic observations, we present a case study of the transition from *ad-hoc* data management to a structured long-term system. Despite its importance, data management is rarely a priority in the research process (Gentzkow and Shapiro 2014, Roche et al. 2022). While formal and informal guidance is available for improving data management at the small scale (e.g., Borer et al. 2009, Gentzkow and Shapiro 2014), many researchers lack concrete knowledge or experience (Carlson et al. 2013, 2015, Federer et al. 2016). Furthermore, data management practices in ecological research are rarely documented in the scholarly literature (Kolb et al. 2013, Hunt et al. 2015, Kaplan et al. 2021, O’Donnell et al. 2021, Urbano et al. 2023). We describe the challenges we faced and provide our rationale for the design and technology decisions we used to solve them. We then synthesize the lessons learned to provide a roadmap for feasible data management practices that are applicable to other research efforts.

### Case study part 1: Design and implementation of a long-term data management system

#### Goals of the case study

Our goals were to implement a long-term data storage system and create an interface for browsing, filtering, analyzing, downloading, and uploading data. Our data management system addresses several common challenges in long-term biological studies. Specifically, we needed to 1) integrate repeated and one-time measurements for the same organisms; 2a) make data accessible to collaborators across multiple institutions; 2b) make some data accessible to the public as papers are published; and 2c) establish a system that, once implemented, will be easy to maintain by future lab members.

#### Overview of the Quercus lobata common garden provenance trial (dubbed “Q-PLAD”)

This study (known as *Quercus*-Plasticity and Adaptation, abbreviated as “Q-PLAD”) is a long-term provenance trial of valley oak (*Quercus lobata*) established in 2012 by principal investigators VL Sork and JW Wright. The project examines the species’ response to climate to answer both basic and applied research questions around evolutionary adaptation and plastic responses to climate in a foundational tree species (Delfino Mix et al. 2015). The trees established in the trial were 6,901 half-sib progeny of 673 adult trees across the range of valley oak (Figure 1, black dots). Progeny were grown in a greenhouse and lath houses for 2 years, then planted in two common gardens at USDA Forest Service sites with contrasting environmental conditions: the Chico Seed Orchard, Chico, CA (Figure 1, red square) and the Institute of Forest Genetics, Placerville, CA (Figure 1, blue square). As of 2024, 3,674 living individuals from 658 maternal lineages are present across both gardens. In 2023, the Q-PLAD study was funded by a National Science Foundation Long-Term Research in Environmental Biology (NSF LTREB) grant, which included support for a formal data management system.

**Figure 1:**
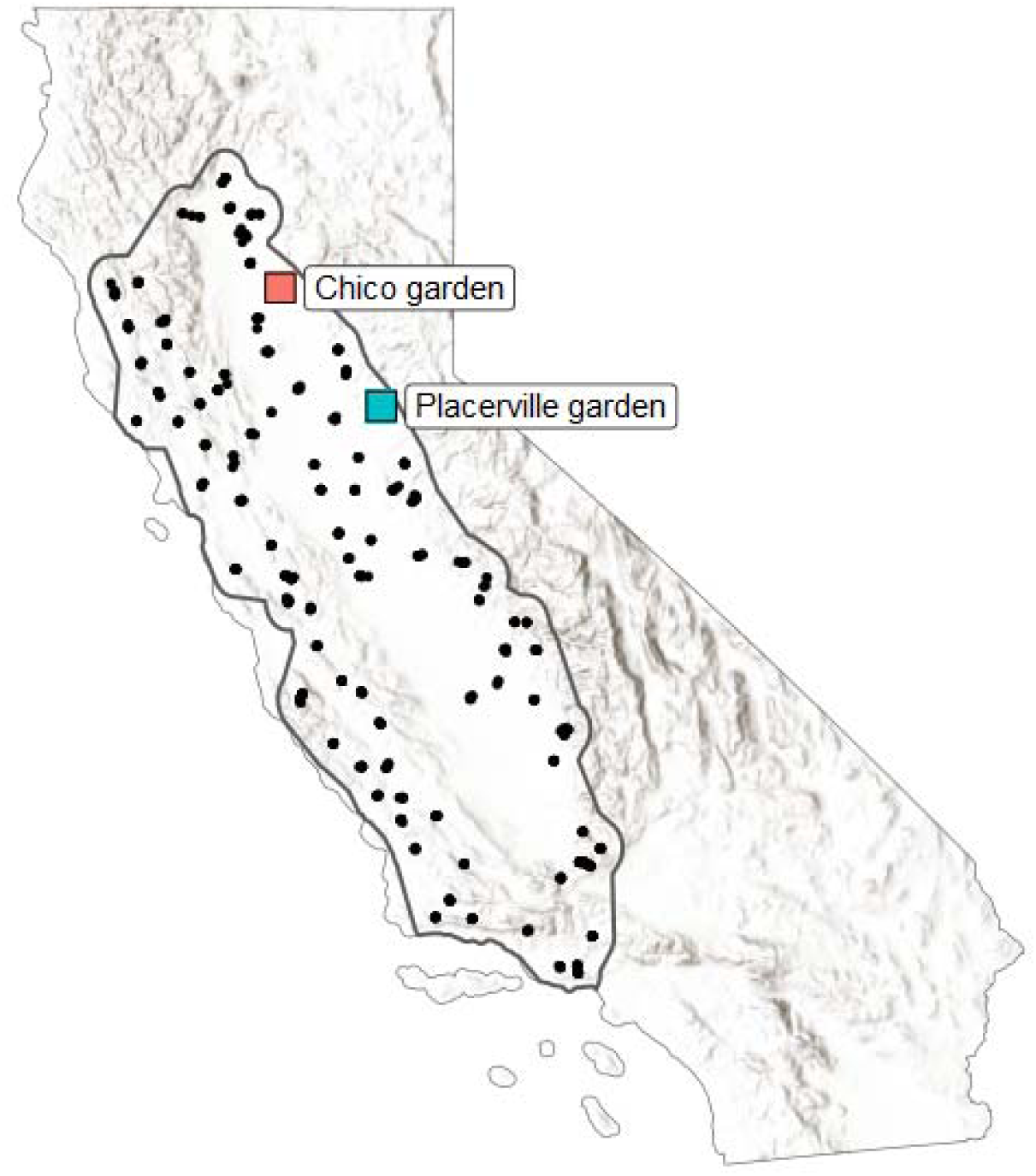
Mid-point localities (black circles, n = 95) of sets of 3-5 maternal *Q. lobata* trees used as seed sources for 658 families planted into two common gardens (labeled squares). Outline represents the theorized current species range based on the distribution of living trees (Davis *et al*. 1998). Labeled squares represent the two common garden locations (red: Chico Seed Orchard, Chico, CA; blue: Institute of Forest Genetics, Placerville, CA). Background shading represents elevation.

The core measurements of the provenance trial consist of annual demographic data (survival, tree size, and acorn count). Principal investigators, postdoctoral researchers, students, and collaborators have also measured a range of additional phenotypic traits at varying temporal scales, including annual phenology (Wright et al. 2021), leaf traits (MacDonald 2017, Ramirez et al. 2020, Ochoa 2024), biomass (Ochoa 2024), leaf physiology (Ramirez et al. 2020, Ochoa 2024), insect gall counts (Ivey, Wright, Sork, work in progress), and disease (Browne et al. 2021).

### Data management challenges

#### Challenge 1: Transitioning from a collection of flat files to a core longitudinal dataset linked to satellite data

Our project required storing the data in a standardized longitudinal format suitable for analysis across years. A long-term dataset will necessarily start as a short-term dataset or series of short-term datasets (Figure 2A). Early in the lifetime of a long-term study, data are often collected and stored in *ad-hoc*, disconnected ways. (e.g., data may be recorded in a field notebook and transferred to a flat spreadsheet). Therefore, it is necessary to transition from a series of discrete data files to a single dataset that can be easily analyzed across years (Figure 2B). In addition, methods may change over time as the study design is refined, which may necessitate changes to variable names and descriptions or addition of new columns to the dataset.

**Figure 2:**
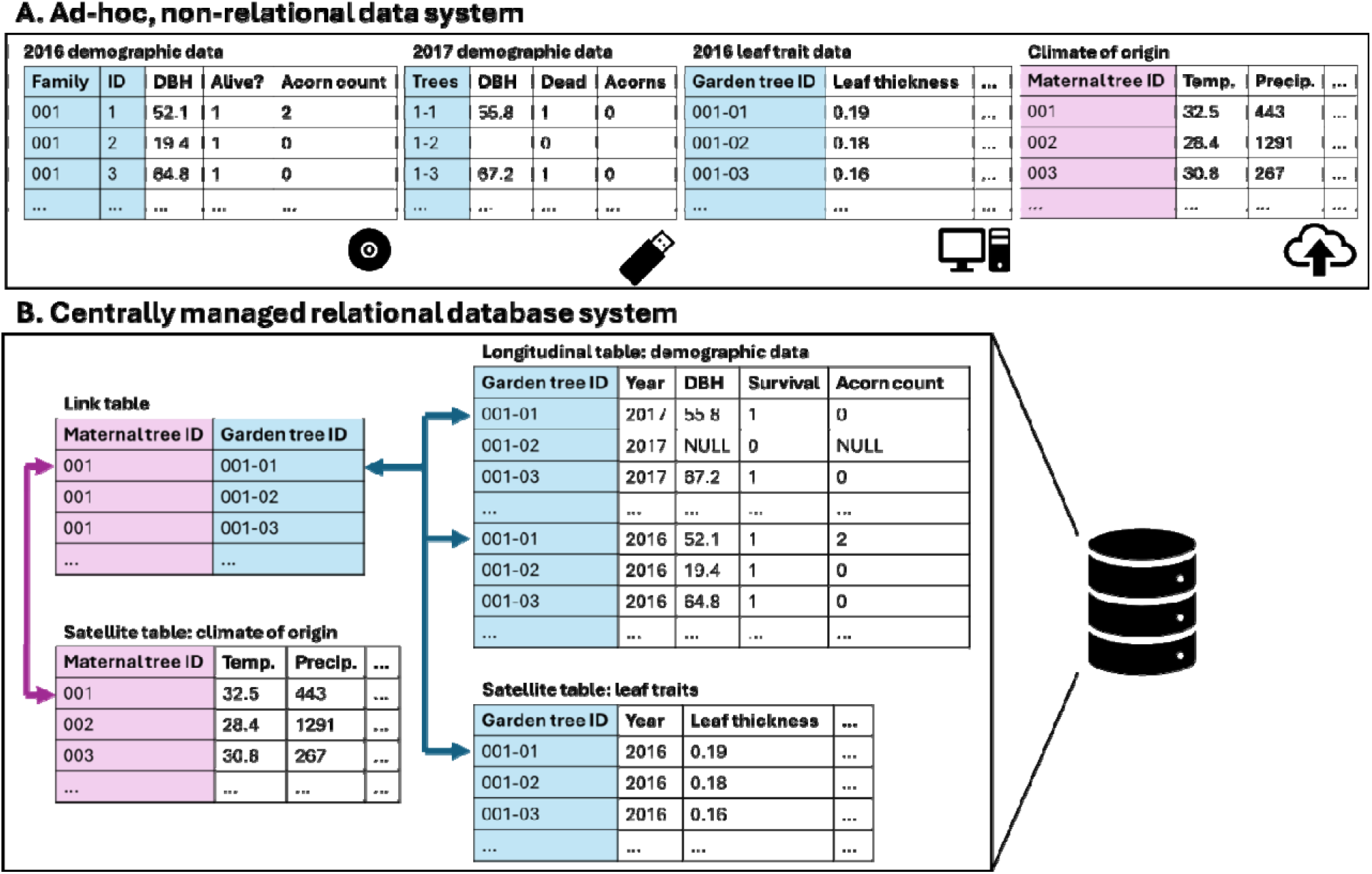
A standardized, relational database design links multiple data types. A: Illustration of an *ad-hoc*, non-relational data management scheme. Datasets from different projects are entered and managed individually, leading to inconsistencies in labeling. Columns highlighted in blue contain equivalent IDs, but non-standardized formats prevent automated linking of data across tables. The ID column highlighted in purple is equivalent to the “Family” column in the 2016 demographic data file, but the data format does not make this equivalence explicit. The 2016 and 2017 demographic data files represent repeated measurements of the same individuals, but are stored separately, which requires that a researcher manually joins them before conducting any combined analyses. Other column names are also inconsistent (e.g., “Alive?” is equivalent to “Dead”). Each file is stored in a different location (compact disc, USB drive, computer’s local hard drive, and commercial cloud storage), which prevents combining datasets, hinders simultaneous access by multiple users, and can cause confusion if multiple versions of the same dataset exist. B: Illustration of a centrally managed relational database. IDs and column names are standardized across tables. Repeated measurements on the same individuals are stored in a single table in long format, which is ideal for data manipulation and analysis (Wickham et al. 2019). Future data can be easily added to the table, making it a long-term management solution. Other data are stored in “satellite” tables linked to the longitudinal table using the unique garden tree ID as a linking key (columns highlighted in blue). In addition, a link table explicitly connects the garden tree ID to the maternal tree ID (column highlighted in purple), allowing for data on maternal tree characteristics to be connected to trees in the garden. Blue arrows show the possible links between tables for garden tree 001-01. Purple arrows show how data on garden tree 001-01 can also be linked to data on maternal tree 001. All data are stored in a central database that users access remotely, which means that updates are immediately accessible by all users. Furthermore, the database platform includes built-in features for backups and archiving.

Long-term studies commonly include a core dataset with repeated measurements as well as ancillary “satellite” datasets that measure the same sampling units but differ from the core dataset in terms of temporal scale, repetition, or scope. These satellite datasets are collected for discrete studies like graduate student research, one-year projects (e.g., physiology experiments), or one-time data collection (e.g., genomic data). They are valuable for current or unanticipated future questions relating to the core data, but they may not be formatted for interoperability with the core data and are at risk of information loss after the collector leaves the lab group (Michener 2006). Therefore, linking satellite data to the core data makes it interoperable and reusable, which allows us to test new research questions.

The core dataset of our common garden study is a longitudinal series of annual measurements (one measurement per tree per year) of demographic data (growth, survival, and fecundity) in the common gardens. Another long-term longitudinal dataset consists of observations of phenology (specifically, stages of leaf emergence at multiple time points per year). In this study, most satellite datasets consist of phenotypic data collected on some or all of the trees in the garden as part of a graduate student thesis (e.g., MacDonald 2017, Ochoa 2024). Additional data were collected when the trees were first germinated and grown in a greenhouse and lath houses (Delfino Mix et al. 2015). Finally, gene expression and methylation data have been collected for some trees in the common gardens, and genomic data have been collected for the maternal trees. Thus, for interoperability and reusability, all data for the same sampling unit must be linked unambiguously.

In addition to linking internal data with other internal data, it is sometimes necessary to link internal data with data from external repositories. Because our study focuses on adaptation and plasticity in relation to climate, we use data on climates at the maternal tree origin sites and at the gardens. While it is not strictly necessary to store these data with our primary data because they are available for download online, ensuring that the same datasets are always used for analysis improves replicability and consistency among studies in the garden. In addition, pulling climate data from external repositories requires additional effort and sometimes intermediate storage of large files. For example, the maternal tree climate dataset was constructed by downloading 38 high-resolution raster files covering the state of California and extracting point values at the maternal trees’ coordinates (Browne et al. 2019). Therefore, storing data in an analysis-ready, pre-filtered format can be valuable even if those data are also publicly hosted elsewhere.

Another challenge was inconsistency among datasets collected at different times. Prior to establishment of the formal data management system, annual data were stored as flat files (.xlsx or .csv) that were created separately each year for data collection and entry. While the data were collected consistently across years, inconsistencies in naming or measurement units caused difficulties for combining data across years for analysis. Commonly, the prescribed, official tree ID (3-digit code for maternal family + number 1-12 for identification within a family) was not recorded in the data files and trees were instead identified based on their location in the garden. While location-based identification did not cause any loss of information, it made it difficult to merge separate tables. In addition, new variables were collected in some years. For example, growth was represented by several distinct continuous measurements (height, basal diameter, diameter at breast height) as trees grew. We also began measuring fecundity in 2023 because trees began producing acorns. While very few trees have produced acorns to date (<10 as of 2025), fecundity will be a key component of the core demographic dataset in the future. Each of these inconsistencies needed to be addressed when we implemented the formal data management plan.

#### Challenge 2a: Making data accessible to collaborators across institutions

Collaborative projects that bridge institutions often run into purely logistical limitations around data sharing. For example, United States federal regulations require that file sharing and storage practices must conform to government records requirements. Also, institutions that use different cloud storage systems at an organization-wide level limit researchers’ ability to create a shared, centralized data repository because permissions create barriers for access to data by external users. Finally, relying on university credentials for data access can hinder data longevity because availability can change if items are tied to user credentials and the user’s account is terminated. Therefore, purely institutional storage solutions (e.g., university subscription to cloud platforms like Google Drive, Box, or Dropbox) are not ideal for sharing collaborative research data. In our case, we needed a system that could be accessed by collaborators at UCLA and the United States Forest Service in both the short term and the long term.

#### Challenge 2b: Making data publicly accessible following publication of papers

Data sharing and open archiving are widely recognized as a crucial part of the data life cycle (Tenopir et al. 2020), so it is useful to manage internal data in a way that makes it easy to share it openly upon publication (Rüegg et al. 2014, Aubin et al. 2020). Open data repositories like EDI, Dryad, and FigShare are stable archives that assign citable Digital Object Identifiers (DOIs) of the data underlying a paper or entire project. We will archive our full dataset in EDI’s repository following the completion of the project because it has robust support for location- and species-linked metadata to maximize interoperability with other data. We also archive data from individual studies on FigShare when papers are published (e.g., Browne et al. 2019, Wright et al. 2021) because it is easy to use and free, and it allows storage of multiple data types including spatial data and analysis scripts.

In addition to accessibility among the scientific community, we also seek to make our published data easily available to conservation practitioners and the public through our web portal. Thus, its interface must allow us to keep unpublished data private and make published data easily accessible, while allowing private data to be made public in the future. Also, our public-facing interface must be informative, intuitive, and approachable so that it can be used by people who are not already familiar with the study.

#### Challenge 2c: Maintaining a long-term database without a permanent, full-time data manager

Another challenge in managing data for small research groups is scaling best-practices recommendations to a level that can be maintained with available personnel and funding. Many recommendations in ecological data management have emerged from large research efforts like the Long-Term Ecological Research (LTER) Network (Michener et al. 1987), whose data management systems are designed to employ full-time data managers (e.g., Kaplan et al. 2021). However, in smaller research projects, data management is usually carried out by the researchers themselves (e.g., Kolb et al. 2013). Thus, some recommended best practices developed for large-scale data infrastructures may be unattainable to smaller groups. While the data footprint (file size, number of datasets, duration of project) of typical collaborative projects is much smaller than massive efforts like the LTER Network, actively maintaining a data management system can still be labor-intensive.

Like many collaborative research groups, we do not have a dedicated data manager for this project. Prior to LTREB funding, all data were managed *ad hoc* by project PIs, graduate students, and postdocs. The LTREB grant funded a postdoctoral researcher to establish a data management system that would be easy to maintain over time. To ensure that the data management system did not rely on continued management by a single person, it needed to be user-friendly enough to serve as the interface for collaborators to access the data.

### Data management solutions

#### Solution 1: Relational database with consistent identifiers to flexibly link tables

We addressed Challenge 1 by storing our data in a relational database management system (RDBMS). This format was an ideal method to maintain a core longitudinal dataset with satellite datasets. An RDBMS allows multiple data tables to be stored centrally and linked by shared attributes. This structure allows existing data to be linked for use in analysis and new data (annual updates to the core data or new satellite tables) to be added consistently.

The core table in the database contains measurements of tree growth, survival, and fecundity in all years of the study. Each row in the table represents an observation on one grid cell in the garden, which may or may not contain a live tree, in one year. The phenology study is also stored as a longitudinal data table but is separate from the core table because it has a different temporal resolution and because we chose to organize tables by data category for ease of use.

All tables are linked by consistent keys, and each table has a primary key that uniquely identifies the sampling unit. For the core data and all satellite tables consisting of phenotypic measurements in the gardens, the primary key is the tree ID (family ID + individual ID) combined with the study year, which we refer to as the observation ID. Because the phenology dataset has multiple observations per year, its primary key is the tree ID + study ID + an additional sampling event count. Finally, data on the maternal tree origin climates are identified using the family ID and locality ID, and data on the climate at the gardens are identified using the Site and Year values. Thus, all keys are human-readable identifiers that reflect real-world relationships among records. This structure makes join specifications transparent and easier to verify.

#### Database development and software

The initial data management plan was prepared in 2022 by VL Sork (principal investigator) and M Funches (database administrator) as part of the NSF-LTREB proposal process. Prior to construction of the database, we manually standardized existing data to create a consistent format for all IDs, measurement units, column names, and column types, and checked for concordance across years. We also compiled existing metadata and supplemented it with additional metadata to describe all variables in human-readable terms.

We created a Microsoft SQL Server database using Microsoft SQL Server Management Studio (SSMS) 2019 version 20.2 (Microsoft Corporation, Redmond, WA) that is primarily managed using software implemented in the R programming language (R Core Team 2025). R is widely used in the scientific community, and its functionality has been expanded beyond statistical analysis to encompass a wide range of data management tools. The “tidyverse” software suite (Wickham et al. 2019) includes packages designed for cleaning and management of data, with much of its functionality based on that of SQL. To construct the database, we used R package “dbplyr” version 2.5.0 (Wickham et al. 2024). The dbplyr package translates R tidyverse commands into SQL queries. Thus, this package facilitates construction and management of an SQL database with little to no direct SQL coding. We also used packages “DBI” version 1.2.3 (R Special Interest Group on Databases (R-SIG-DB) et al. 2024), and “odbc” version 1.6.1 (Hester et al. 2025) to remotely access the database via R. Dbplyr communicates with package DBI for back-end query generation. Finally, package odbc provides a fast, efficient implementation of the Microsoft Open Database Connectivity interface (Microsoft Corporation, Redmond, WA) in R, which is used to send and receive information to and from the database. Thus, all data can be cleaned and quality checked in R, then directly uploaded to the database without intermediate storage on local computers or other repositories. This centralizes version control because updates are immediately reflected for all users.

Microsoft SQL Server databases can also be managed using the graphical user interface (GUI)-based Microsoft SSMS, which provides an interface for executing and saving SQL commands as well as interactive tools for creating and managing tables. For example, tables can be created using an import wizard that supports flat file formats including CSV. While most table management and data addition was done using dbplyr and DBI, we set column types, primary/foreign keys, and table access permissions using SSMS. Finally, we used a private GitHub repository for explicit version control of data and related scripts.

#### Solution 2: Web portal interface and rotating data manager position

To address Challenge 2, we constructed a user-friendly web portal interface with an internally managed permission system. The database and web portal are both hosted on infrastructure owned and maintained by the UCLA Life Sciences Computing department. The web portal allows internal collaborators to access the data and upload new data. In addition, a subset of data are accessible to the public. Credentials are managed through the free tier of a commercial authentication service. Data permissions are managed directly through the database, which allows for very granular changes to access for different users. Permission can be granted by table or by attributes of data within a table, which for example allows us to keep data from the most recent study years private.

#### Web portal application development and infrastructure

The web portal interface was constructed using the Python-based open-source Plotly Dash framework (Plotly Technologies Inc., London, UK). Plotly Dash has extensive features for creating interactive data visualizations and can also be extended with the inclusion of additional third-party Python packages. All coding is done in Python instead of specialized web programming languages so that it can be maintained in the future by lab members without web design experience. Prior to construction of the final web portal interface, we created a prototype using the R Shiny framework (Chang et al. 2023) to test features. The Plotly Dash interface was then constructed by a team of UCLA undergraduate computer science students (J. Kim, E. Dao, E. Wu, J. Yao) as an independent research project. We created the following features in the app: 1) data access, filtration, joins, and downloads; 2) data visualization, mapping, and statistical analysis; and 3) uploading and submission of new data to the database.

The web portal interface is hosted on a small virtual server managed by UCLA Life Sciences Computing, running Ubuntu version 22.04.5 LTS (ubuntu.com). We installed RStudio Server version 2023.9.1.494 (RStudio Team 2022), which allows for easy deployment and management of the application. The application is hosted through a nginx proxy (nginx.org) on the server. Thus, we did not need a paid subscription to a commercial web hosting service.

#### Authentication, security, and permissions

To allow for secure access to private data by project personnel, we deployed an authentication system using the free tier of Auth0 (Okta Inc., San Francisco, CA). Auth0 allows users to set up individual accounts either with a custom username and password or by linking their Google accounts. Because all collaborators have institutional Google accounts, this provides a convenient but optional method to connect to the application.

The system also allows the data manager to control access to data by assigning roles. The data manager sets user roles within the Auth0 system, and all permissions are granted to the roles rather than users. Currently, we have three roles: “read,” “upload,” and “public.” The read role has full read access for all data tables, and the upload role has write access for the holding tables to which new data are uploaded. The public role applies to users who are not logged in and has access to a subset of published data. Users can be assigned to any combination of roles. All queries to the database are conducted programmatically by the web portal based on a role parameter passed to the app by the Auth0 system. Therefore, users’ data permissions are managed directly through the Auth0 interface without requiring any separate modifications to the database. The roles’ permissions are managed in Microsoft SQL Server Management Studio using row-level security functions (Baldwin 1990) for the main table and table-wide permissions for other tables. We use row-level security to control access to data by year, but the same method could for example limit access by site or tree ID. Finally, it is easy to create additional roles if our security needs change in the future. Thus, we have granular and flexible control over internal and external users’ access to the data.

### Case study part 2: Demonstration of the data management system

#### Data

As of 2026, the Q-PLAD database contains over 376,000 observations from the common garden with metadata describing all variables and tables (Figure 3). Most of the raw observations consist of spring phenology data, which have been collected in most years, and growth/survival data, which have been collected annually for all trees in the gardens. Phenotypic data from the garden are linked to climate data at the gardens and the trees’ origin sites via a series of linking tables. For easier data retrieval, we also store calculated columns along with raw observations. For example, the main phenology table contains an observation for each tree at each sampling point in each year (long format) and an auxiliary table contains a summarized version of the data with columns representing the first occurrence of each of five budburst stages. Likewise, because many trees were mistaken for dead but later resprouted from the base, the survival/growth table contains columns for the raw survival observations and the corrected survival values from subsequent years.

**Figure 3:**
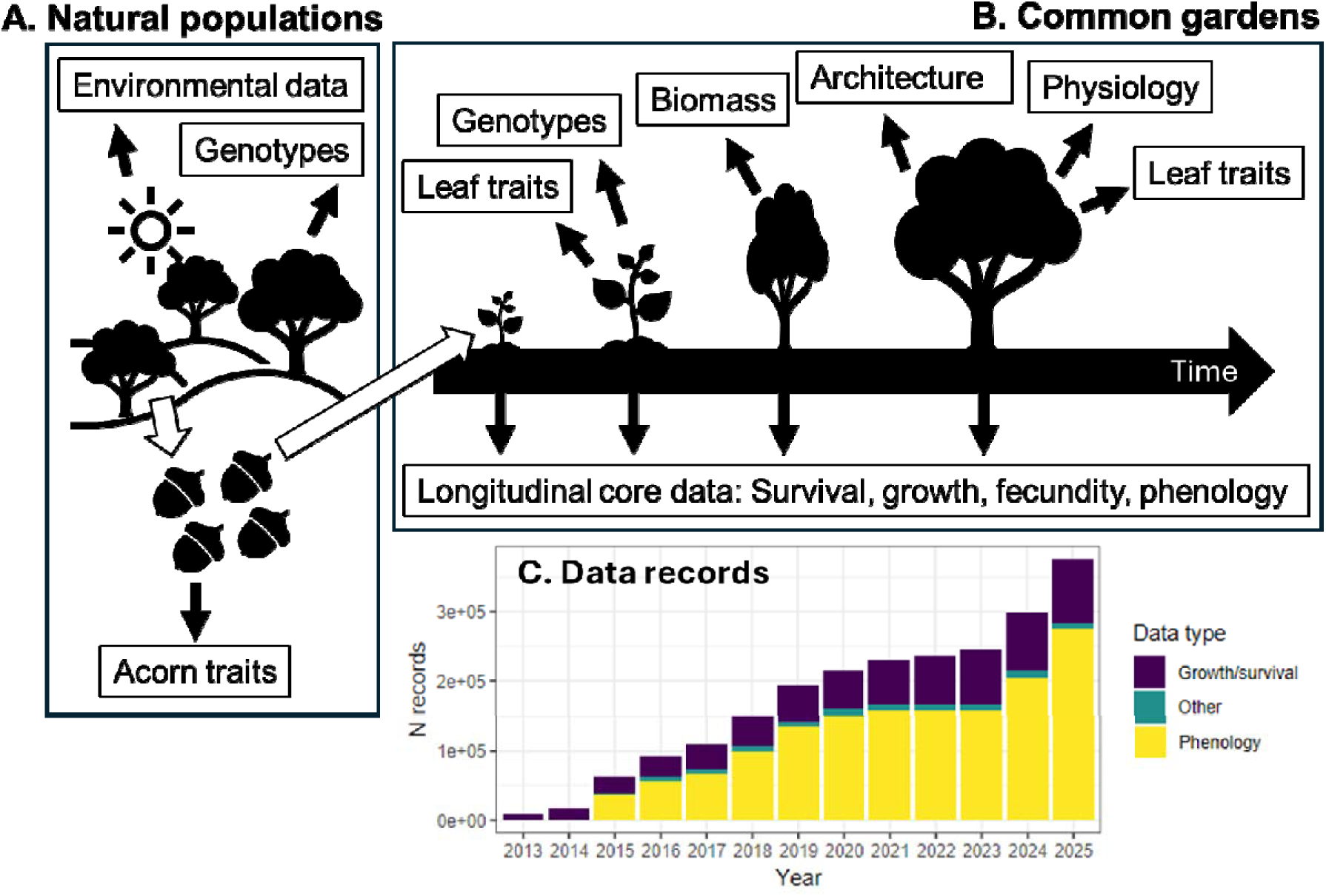
Common garden study creates large volumes of linked data at varying scales and time points. A: Acorns were collected from natural valley oak populations to initiate the common garden study. Data products from this stage of the study include genotypes of the naturally growing trees, environmental characteristics of their sites, and details from acorn collection. **B:** Core data (survival, growth, fecundity, and phenology) have been measured annually on each tree in the common gardens from 2013-2025. Additional phenotypic and genotypic measurements have been collected in some years as part of other projects that leverage the common gardens. **C:** Cumulative count of data records collected during the common garden study, 2013-2025. Colors represent the data types (growth/survival, phenology, and “other”, which primarily consists of trait, genetic, or epigenetic measurements collected in a single year). Phenology comprises most data records because it is measured at multiple time points per year.

#### Summary of data pipeline

Users access the database through the web portal interface, which is hosted on a lab-managed virtual server and communicates directly with the database (Figure 4). The data manager also directly accesses the database when adding new data. Users are authenticated before accessing the web portal interface and their level of access to data is determined by their role within the project. User accounts and permissions are handled by the data manager.

**Figure 4:**
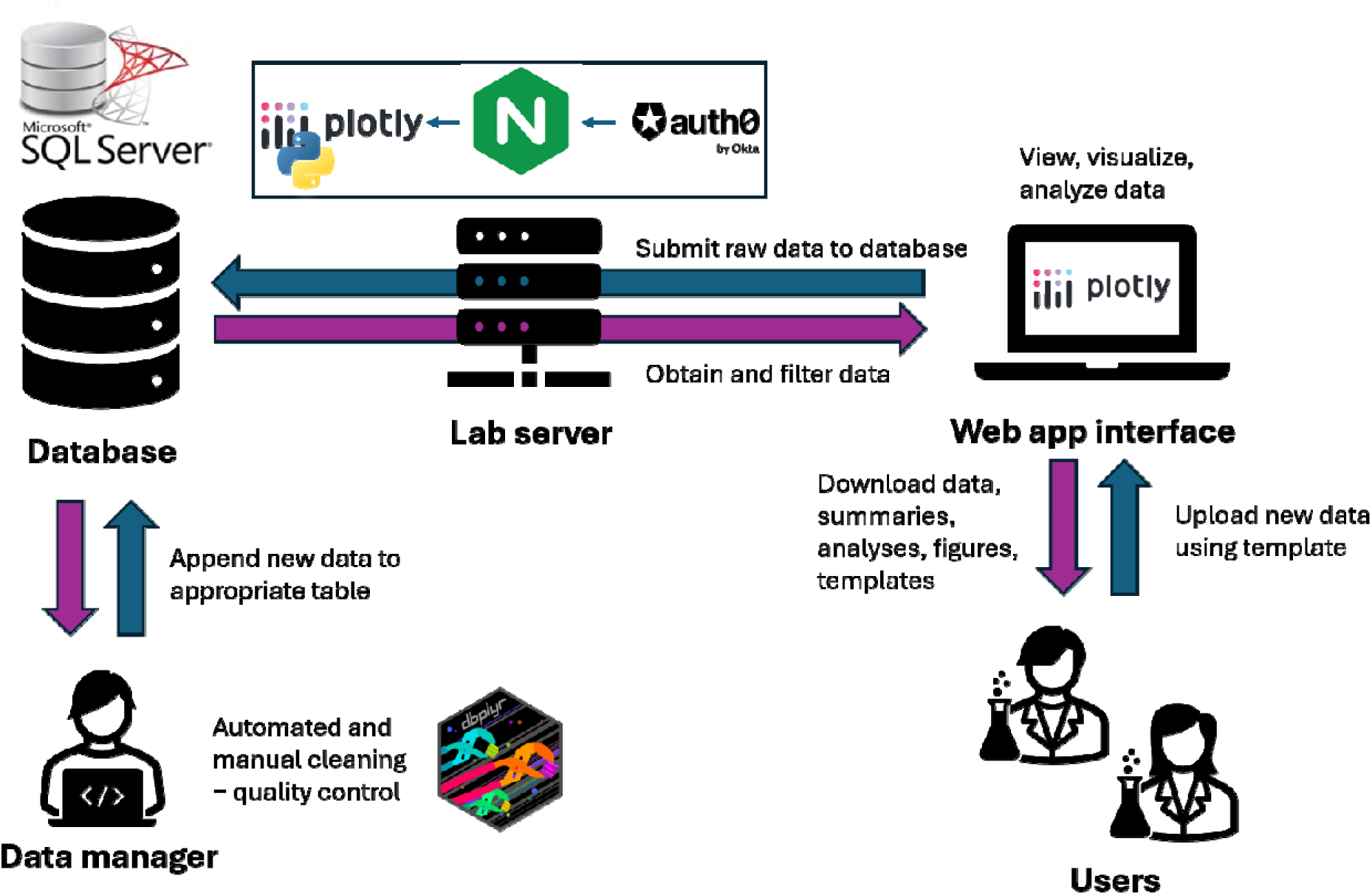
Summary of data pipeline. Blue arrows represent new data added to the database, while purple arrows represent data accessed by users. Software logos are shown for demonstrative purposes. Plotly Dash (Plotly Technologies Inc., London, UK) is a Python-based framework for developing web applications. Auth0 (Okta Inc., San Francisco, CA, USA) is a system for authenticating user credentials. Nginx (nginx.org) is a proxy system used here to host applications on a server. Microsoft SQL Server (Microsoft Corporation, Redmond, WA, USA) is a relational database management system. Dbplyr is an R-based software package for querying SQL databases, used here to create scripts for data cleaning and quality control.

#### Data collection and initial entry

Our core measurements are recorded in the field on waterproof paper sheets and directly into Google Sheets spreadsheets using a handheld tablet to create an independent entry. Paper sheets are digitally scanned immediately after data collection and archived in a shared archival Google Drive folder, and the physical copies are stored permanently in a fireproof vault at the Institute of Forest Genetics. Immediately following data collection, paper sheets are entered in Google Sheets spreadsheets. The raw spreadsheets are labeled as raw data and remain accessible in the Google Drive archive as a backup. This duplication of data collection is optional but has been useful for checking data errors when proofreading the Google Drive data collected in the field.

#### Uploading new data

Users upload new data through the web portal interface (Figure 5). First, a user downloads the appropriate template for the dataset. Templates are in .xlsx format and contain the following sheets: 1) the blank datasheet; 2) a README tab with detailed, plain-language instructions for use; and 3) a metadata tab with variable names, data types (as classified in the related database table, e.g., integer, float, character), and descriptions. Upon initial upload, the web portal allows users to preview the new data in an interactive table and prompts the user to select the appropriate template. Several checks are then automatically carried out: 1) all column names in the user data match the names expected by the template; 2) the table is not empty; 3) all values in the user data are of the data types expected by the template; and 4) all additional optional data columns (available for users to submit new data not already represented by an existing column in the database) with entered data are described in the metadata tab. Any failed check returns an error message explaining the problem. Additionally, a warning is given if any rows are missing data.

**Figure 5:**
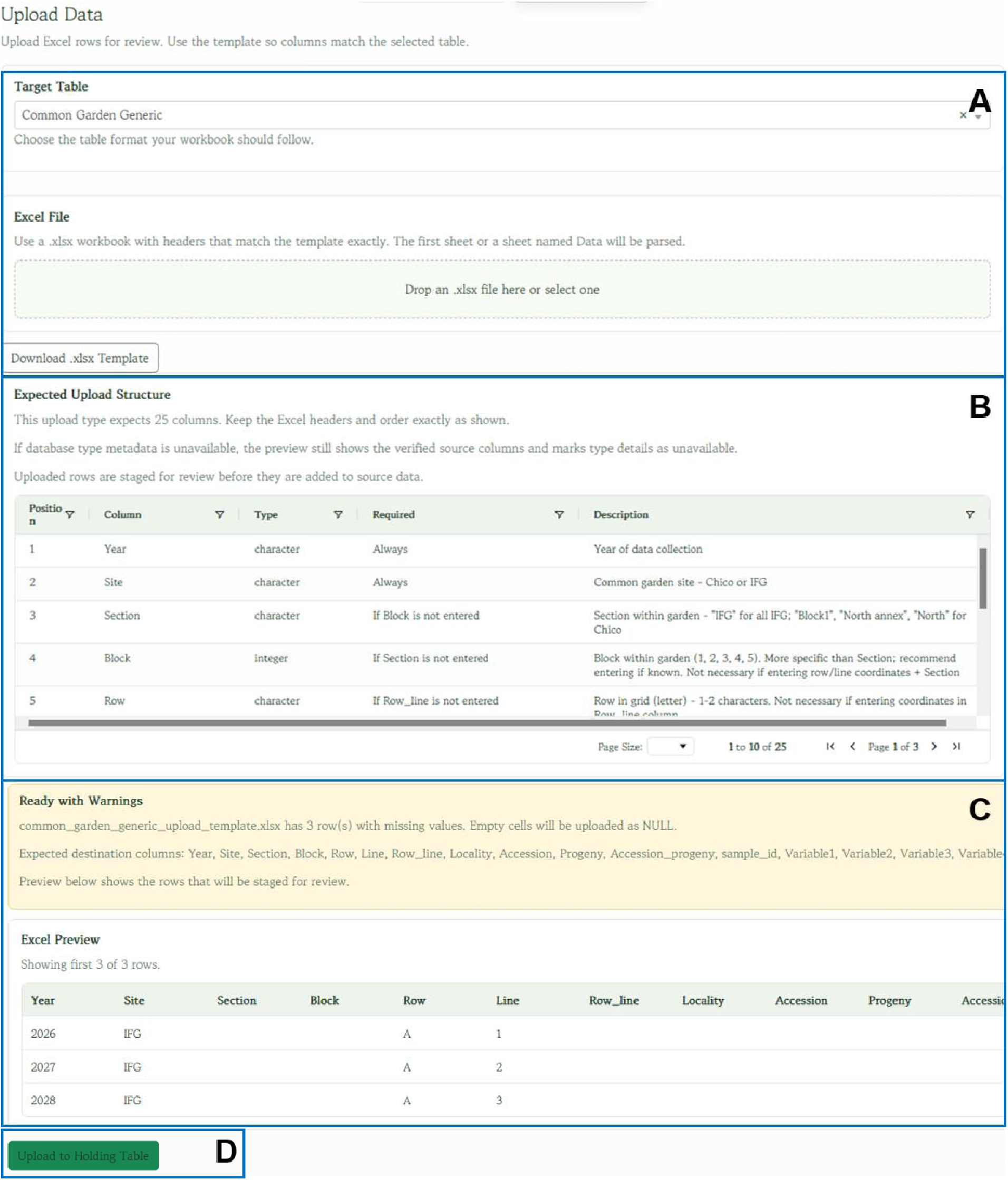
Web portal allows users to easily upload new data to the Q-PLAD database in a consistent format. A: Selection of a blank template for download and upload. Here, the “Common garden – generic” template is selected. **B:** Metadata and descriptions of columns in the selected template. The description field includes data entry instructions for each column. **C:** Preview of data to upload, including number of rows. In the example shown, the interface gives a warning that the uploaded datasheet has missing values but still allows submission to the holding table. **D:** Button to submit data to the holding table.

The preliminary checks are only intended to prevent accidental submission of incorrect data. Further quality checks are conducted by the data manager before new data are published. To prevent accidental or malicious code injection (SQL commands entered by users that affect the database in unintended ways), all commands passed directly to the database are handled by the application and all user text inputs are sanitized in multiple steps. A successful submission to the database results in the user data being appended to the matching holding table in the database (with an added column consisting of a unique, time-stamped submission ID). The holding tables are only accessible by the data manager.

#### Data cleaning

Data cleaning is conducted by the data manager using automated checks followed by manual review. All raw data are retained in uncorrected format and any changes are made through scripts instead of edits to the raw spreadsheets (Borer et al. 2009). First, columns are checked to confirm that values match the expected data type. Next, relationships between size variables, such as diameter at breast height (e.g., DBH vs. height; DBH_t_ vs. DBH_t-1_) are plotted and visually assessed. Further automated checks include ensuring that all trees recorded as alive have size measurements, verifying that the total number of rows matches the number of grid spaces in the garden, and that size measurements are concordant with previous years of data (e.g., DBH_t_ > DBH_t-1_). Records that deviate from these rules are flagged and checked by the data manager.

Flagged data are first checked against comments (e.g., tree recorded as having resprouted from a dead stem), then the raw entered data (to ensure that the data cleaning pipeline itself did not introduce unexpected behavior), then the paper sheets (to check for data entry errors). If the flagged data point is confirmed to be accurate, we compare it to the previous two years of data for the same tree and check for clerical errors in the previous years. Because remaining discrepancies cannot be confirmed as errors, they are retained in the stored data. Additionally, as trees can be apparently dead in one year but resprout in subsequent years, we programmatically change all “dead” values to “alive” if they precede an “alive” value and separately retain the uncorrected survival column for archival purposes.

#### Addition of new data to core database tables

Following data cleaning, the data manager appends the new data to the appropriate database table using function DBI::dbAppendTable. If new data replace some or all existing rows, the function dbplyr::rows_upsert (which ignores rows that are identical to rows already stored in the table) is used instead. We use this method because other R-based functions for database updates (e.g., overwriting tables with DBI::dbWriteTable) work by deleting and re-uploading the table, so table attributes like permission settings and ID keys are lost. To preserve an unaltered copy of each year’s longitudinal data without adding non-core columns to the longitudinal tables, we also store the dataset as a separate flat file that can be viewed and downloaded.

#### Data access, visualization, analysis, and downloading

Users can view, download, visualize, and analyze data using the web portal interface (Figure 6). In the example shown below, the user seeks to test whether elevation of origin affects trees’ cumulative growth as of 2024. The interface works through the following sequence of user inputs: First, the user selects desired columns (organized by data category, e.g. phenology or growth) and has the option to filter rows by garden or study year (Figure 6A). Based on the variables selected, table joins then take place on the server side without further input from users. In the example shown, the user has selected tree height and elevation of origin as the variables of interest (Figure 6A). Individual ID, family ID, locality ID, site, and year columns are automatically included in the table to uniquely identify each data record. Interactive tables are displayed using the “dash-ag-grid” Python package (https://dash.plotly.com/dash-ag-grid), which implements the AG Grid JavaScript library (AG Grid Ltd, London, UK) in the Dash programming framework. The resulting table is then displayed to the user, and they can then apply more specific filters (Figure 6B). Here, the user could filter specific known trees based on ID fields or filter trees based on the numeric variables of interest.

**Figure 6:**
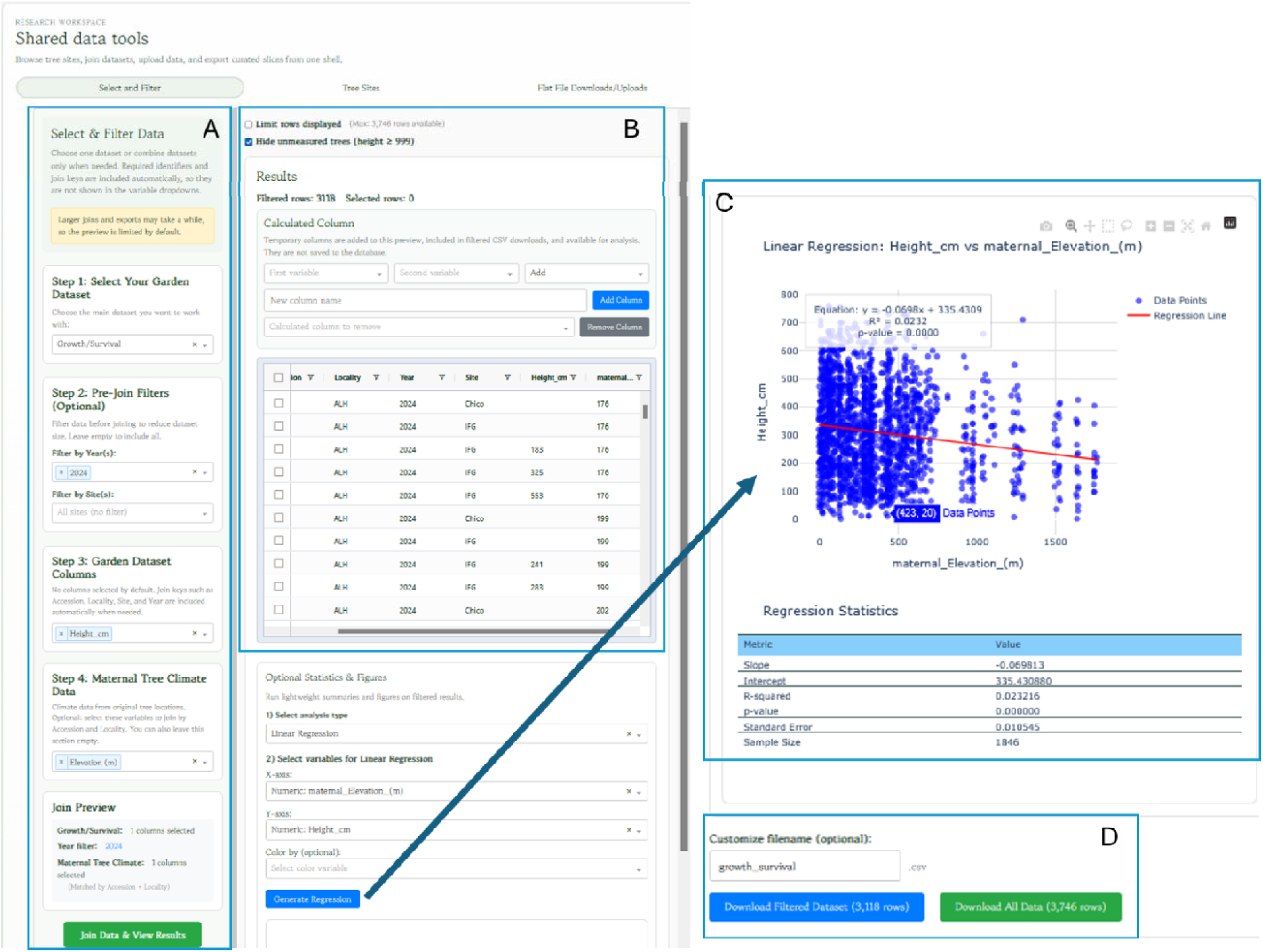
Web portal interface for selecting, filtering, plotting, and downloading data from the Q-PLAD database. Each section of the interface is outlined in blue. **A**: User inputs to select variables from listed categories. **B**: Preview of first 10 entries in the table generated from user’s queries in panel **A**, with option to display more entries and filter dynamically based on any column. **C**: Customizable figure that dynamically plots the data shown in panel **B**, with options to run statistical tests or view records for selected points. In this example, a scatterplot is generated with origin elevation on the x axis and tree height at the common gardens (in year 2024) plotted on the y axis. A linear regression best-fit line and statistical results are also plotted. The resulting figure can be further edited and saved as a PNG file. **D**: User can download the selected data as a .csv file with a custom file name. Number of rows is displayed here.

Next, users can visualize the selected data using a flexible graphing tool that generates figures based on the selected variables (Figure 6C). The tool uses Plotly’s data visualization package to generate graphs. Basic statistical tests (linear regression, ANOVA) can also be run on the selected data, using methods from Python libraries “SciPy” (Virtanen et al. 2020) and “Scikit-learn” (Pedregosa et al. 2011). Here, the user has selected maximum origin temperature as the independent variable, which is displayed on the x-axis, and tree height as the dependent variable, which is displayed on the y-axis. The interface creates a scatterplot and runs a linear regression. The user has selected the option to plot the regression line on the figure. Finally, data can be downloaded as a .csv file to the user’s local machine for more complex analyses (Figure 6D). The download button displays the number of selected rows to ensure that the user is downloading the intended data and allows the user to customize the file name.

### Synthesis

#### Lessons learned

Transitioning from an *ad-hoc* data management strategy to a formal data management system is essential for long-term research programs. Our strategy of combining a relational database system and custom interactive web portal interface was effective in organizing data and supporting long-term access within the research group. The combination of a relational database with a user-friendly web portal reduced the usability barriers that often accompany more formal database systems (e.g., Kolb et al. 2013). Thus, our system addressed the two central challenges: Harmonizing data from multiple sources and making it accessible to collaborators and the public.

Our first lesson learned for effective data management was that standard, unambiguous identifiers across all datasets are essential for integrating data. Enforcing standardization as early in the process as possible reduces the time and effort required to retroactively add or adjust identifiers and reduces the risk of data loss or misinterpretation caused by ambiguity. In our case, identifiers for the trees in the gardens were recorded very consistently from the beginning of the project and already linked to identifiers for the maternal trees, so we did not need to create any retroactive identifiers. Regardless, we still needed to correct minor inconsistencies in ID formats including inconsistent separator characters. As a result, we found that specifying all details of ID data formats in advance is effective for ensuring compatibility across datasets.

A second lesson learned was that enforcing column names, data types, and key relationships at the point of upload is useful for preventing any new inconsistencies. In our database, column names and data types, as well as the relationships between identifying columns, are defined *a priori* and enforced by the database for newly uploaded data. This enforcement prevents conflicting formats or identifiers among datasets. Furthermore, character or string formats were more robust for IDs than numeric formats because storing IDs numerically led to unexpected software behavior like automatic type conversion or parsing separators as operators. Uploading all new data via templates minimizes the risk of future inconsistencies and allows for more of the data cleaning process to be scripted rather than done manually.

Appointing a member of the research group to serve as the data manager can centralize the organization of data, especially integration of new and existing data (Hunt et al. 2015). After the initial establishment of the system, the data manager position is less intensive and thus can be filled part-time by a graduate student or postdoctoral researcher. Specifically, the data manager is only responsible for periodic data cleaning and quality control checks when new data are added, whereas authorized users can access the data through the web portal. Finally, the data manager role can rotate between lab members, which helps to establish institutional memory over the course of the project (Lamb 2017). The temporary, rotating data manager role is therefore a relatively low-effort way to centralize internal data management.

Written documentation of early decisions was a critical resource when transitioning from the initial *ad-hoc* data management to our formal system. Written notes from previous personnel were especially helpful for clearing up uncertainty and preventing further propagation of errors. At the scale of typical academic research labs and small collaborations, clear documentation of file contents and naming conventions can be sufficient for effective organization, especially if they are maintained regularly by the data manager (Edwards et al. 2011).

In some cases, storage efficiency may be less important than usability. In biological studies, experimental or observational datasets stored in tabular formats tend to be relatively small, on the order of kilobytes or megabytes, whereas true “big data” products like genomic or high-resolution remote sensing data can take up gigabytes or terabytes (Recknagel and Michener 2018). This data footprint means that we can often sacrifice storage efficiency for convenience. For example, it can be useful to store redundant ID fields because they are frequently needed for joining tables or to organize tables based on biologically meaningful categories for ease of analysis, even if some columns will have missing values as a result. For small datasets, a relational database system can be valuable for organizing and consistently linking disparate tables even if the volume of data is low enough to be stored in flat files.

Even if a formal database system is not feasible, researchers can still adopt core data management principles through simpler tools and workflows. Detailed, regularly updated protocols and records for data handling can be easily implemented using tools like GitHub, but they can also be entered by hand and stored in shared cloud folders. Services like Google Drive, Microsoft Sharepoint, and Box have the benefit of automatically logging and versioning changes by all users. Indeed, we continue to use Google Drive in the initial phase of our data pipeline and for storing digitized scans of paper data sheets. In addition, existing systems can be incrementally improved through simple workflow changes based on established recommendations (e.g., adhering to a practice of leaving all raw data unedited and only making alterations via reproducible scripts; Borer et al. 2009, Gentzkow and Shapiro 2014). These improvements are software-agnostic and require relatively little effort by researchers.

#### Additional benefits of our data management system

Beyond addressing our core objectives, the data management system also had benefits for project planning and readiness for long-term archiving. First, the underlying design can be adapted to future studies. We are initiating another common garden study of oak adaptation to climate change, which will generate data that will be compared with Q-PLAD. We will apply the same data management framework discussed here. Second, quick and easy access to past data via the web portal interface facilitates design of follow-up sampling and new research projects. We used the web portal extensively to assist with planning of acorn collection for our new project by mapping the GPS coordinates of valley oak trees on which we had collected phenotypic and genetic data. In addition, the interface now contains updated information on survivorship and physical accessibility of the wild-growing adult trees, which will be used to plan future field work. Finally, because metadata are stored in the database and all identifiers are consistent, it is well structured for long-term archiving in a public repository (Michener 2006, Porter 2018). Therefore, we found that implementing a data management system had several secondary benefits, further demonstrating its value.

## Conclusion

In conclusion, this case study demonstrates how building a formal data management plan improved data organization and accessibility for a long-term common garden experiment. The resulting infrastructure streamlined data access for collaborators in the short term while also facilitating long-term sharing and archiving for future researchers. Although establishing the system required careful planning and collaborator buy-in, modern software tools allowed us to develop a robust and maintainable system that can be managed by researchers with little or no prior database management experience.

## Author contributions

VLS and JWW secured funding and designed the common garden study. MF and VLS wrote the data management plan. ARBG implemented the database and first version of the web portal, as described in the data management plan, with support from MF and input from VLS and JWW. JK, ED, JY, and EW built the second version of the web portal with supervision from ARBG and VLS. ARBG wrote the initial draft of the paper, and VLS and JWW contributed edits.

## Acknowledgements

We acknowledge the native peoples of California as the traditional caretakers of the ecosystems from which these data were collected. We thank Annette Delfino Mix, Courtney Canning, and Lisa Crane for their assistance in establishing and maintaining the provenance trial. We thank Luke Browne for initial organization and cleaning of 2013-2017 data, and Marissa Ochoa and Berenice Badillo for their contributions to management and organization of 2018-2022 data, as well as numerous past and present Sork Lab members and volunteers who assisted with data collection. We also thank UCLA Life Sciences Computing personnel Jonathan Rodgers, Andrew Tran, and Ray Yamauchi for technical assistance and support. Finally, we thank Robert Payn, Venice Bayrd, Evan Kane, Lucas Nave, Benjamin Wong Blonder, and Peter Groffman for graciously providing advice on data management, and the following people for sharing their own data management plans: Juliana D’Andrilli, Marc Peipoch, Michael DeGrandpre, Robert Payn, Megan DeMarche, Meredith Zettlemoyer, William Morris, David Holway, Neil Tsutsui, Jess Zimmerman, Margaret Metz, Jerry Melillo, Kristen DeAngelis, Serita Frey, Matthew Forister, Zachariah Gompert, Lucas Nave, Scott Collins, Christopher Solomon, Adrian Rocha, Peter Groffman, Evan Kane, Jason Keller, Osvaldo Sala, Kevin Wyatt, Merritt Turetsky, Susanne Euskirchen, Benjamin Wong Blonder, David Koons, Nora Underwood, and Seema Sheth.

This research was supported for ten years by funds from the USDA Forest Service Pacific Southwest Research Station, California Department of Forestry and Fire Protection, and UCLA. Since 2023, data collection and management plan development were supported by an NSF long-term research grant (LTREB-2232794). The findings and conclusions in this publication are those of the authors and should not be construed to represent any official USDA or U.S. Government determination or policy. Any use of product names is for informational purposes only and does not imply endorsement by the U. S. Government.

## Boxes

### Box 1.

#### Applying the “FAIR” Principles to internal data management.

Data management and sharing practice is typically rooted in the FAIR Principles (Findable, Accessible, Interoperable, Reusable; Wilkinson et al. 2016), which have received widespread adoption among institutions focused on data sharing and integrity (Berberi and Roche 2021). While the FAIR principles were developed in the context of data sharing, they can also be applied to internal data management systems.

**Findable** data files are unambiguously inventoried, organized, and named. **Accessible** data files are stored in shared folders or repositories that will remain accessible to all collaborators for the duration of the study and beyond. **Interoperable** data files follow consistent internal naming conventions and file formats so that datasets can be combined. **Reusable** data means that raw data are archived long-term and readily available for future use, even if the research has already been published.

### Box 2.

#### Our data management system adheres to the FAIR Principles

We established a system to make data Findable, Accessible, Interoperable, and Reusable. First, we have improved the findability of the data by combining all tables into an unambiguous centralized repository, replacing a decentralized system that could lead to uncertainty about where to find data. In addition, the database provides enforced version control with robust backups of data and tracking of changes. Accessibility was improved by creating an interface to the database that allows for simultaneous access of the same data by multiple people without concern of data migration or issues with sharing and permissions faced when using subscription-based services. Interoperability and reusability were improved through the inherent structure of a relational database system. By defining and enforcing consistent IDs for measurements and storing all data in a central repository, we have ensured that information can easily be harmonized across sources now and in the future.

